# Aneuploid pq split chromosomes are associated with reduced survival in human cancers

**DOI:** 10.64898/2026.12.11.773391

**Authors:** Klaske M. Schukken, Tanuja S. Desai, Barbara Hernando, Jason M. Sheltzer, Sarah J. Aitken

## Abstract

Aneuploidy is a hallmark of cancer, occurs in 90% of human tumors, and is associated with reduced patient survival. Previously, whole chromosome aneuploidy and arm-level aneuploidy have been considered largely interchangeable, differing only in the degree of imbalance. Here, we define “pq split” as (sub)metacentric chromosomes in which the p and q arms exhibit differing copy numbers. We analyze MSK-MET and TCGA patient cohorts to investigate the effects of pq split chromosomes and whole chromosome aneuploidy on patient overall survival. We find that patients with pq split chromosomes showed significantly shorter median survival than those with whole chromosome aneuploidies. Tumors with a higher number of pq split chromosomes showed lower median survival across multiple cancer types and for the majority of metacentric chromosomes. We also report some exceptions where a specific pq split chromosome is associated with longer median survival than whole chromosome aneuploidy, such as chromosome 16 in breast cancer and chromosome 10 in brain cancers. Overall, the number of pq split chromosomes in tumors is significantly associated with a reduced median patient survival in a pan-cancer analysis.

## Introduction

Aneuploidy is the gain or loss of whole chromosomes or chromosome arms in a cell. Ninety percent of human tumors contain some degree of aneuploidy(Weaver and Cleveland 2006), and in aneuploid tumors, an average of 25% of the chromosome arms are aneuploid(Liu et al. 2018; Nguyen et al. 2022; Taylor et al. 2018; Shukla et al. 2020). A tumor’s total aneuploidy score, often defined as the total number of aneuploid chromosome arms, is strongly linked to lower patient survival across multiple cancer types(Davoli et al. 2017; Shukla et al. 2020; Spurr et al. 2023; Xu et al. 2016; Zheng et al. 2025).

In addition to the overall aneuploidy score, the gain or loss of specific chromosome arms has also been linked to tumor development, tumor subtypes, and adverse patient outcomes. Tumors tend to select for the gain of chromosome arms containing important oncogenes and loss of chromosome arms containing tumor suppressor genes(Davoli et al. 2013). For example, the frequent loss of chromosome 10 in gliomas has been linked to shorter survival(Balesaria et al. 1999; Nair et al. 2024), which is attributed to the loss of the critical tumor suppressor gene PTEN(Sasaki et al. 2001). Gain of chromosome 1q has also been shown to be necessary for transformation of certain *TP53*-wildtype (*TP53*-WT) cancer cell lines(Girish et al. 2023). This is in part because *MDM4* (a *TP53* inhibitor) is encoded on chromosome 1q, and gain of 1q leads to overexpression of *MDM4* and reduced *TP53* activity. The gain or loss of specific chromosome arms can also be used to support the diagnosis of tumor subtypes. For example, the loss of chromosome 16q supports the diagnosis of lobular breast cancer(Li, Joshua J.X. and Tse, Gary M. 2021; WHO Classification of Tumours Editorial Board 2019), and the loss of 3p is a hallmark of renal clear cell carcinoma(Zbar et al. 1987). However, copy numbers of specific chromosome arms of interest are often reported or categorized without taking into account whether it is a whole chromosome aneuploidy or arm-level-only aneuploidy.

We considered whether aneuploid whole chromosomes and arm-level gains and losses in human cancers were associated with similar patient overall survival (referred to as “survival”). “Arm-level aneuploidy” often refers to a method of reporting aneuploidy at the level of arm copy number, regardless of whether those arms are part of a whole chromosome or arm-level only aneuploidy. Therefore, we define aneuploid chromosomes where the p arm and the q arm exhibit different copy numbers as “pq split chromosomes”. Most previous studies have treated whole chromosome gains or losses and pq split chromosomes as largely interchangeable forms of aneuploidy, differing only in the degree of DNA copy number imbalance(Davoli et al. 2017; Shukla et al. 2020; Spurr et al. 2023; Xu et al. 2016; Zheng et al. 2025). While some studies have shown that whole chromosome gains tend to reduce growth of cell lines(Stingele et al. 2012; Sheltzer et al. 2017), certain pq split chromosomes have been reported to increase cell growth(Girish et al. 2023) and be associated with reduced patient survival(Bökenkamp et al. 2025). However, the association between pq split and whole chromosome aneuploidy with patient survival has not previously been investigated. Here, we find that patients with tumors containing pq split chromosomes had significantly shorter median survival compared to patients with aneuploid whole chromosomes across multiple cancer types and for the majority of chromosomes.

## Results

### Tumors with pq split chromosomes are associated with significantly reduced patient survival

We wondered whether there were differences in median survival between cancer patients whose tumors had aneuploid whole chromosomes and those with pq split chromosomes. To address this, we analyzed the MSK-MET (n = 25,775 tumor samples)(Nguyen et al. 2022) The Cancer Genome Atlas (TCGA) (n = 10,522 tumor samples) datasets(Liu et al. 2018; Cancer Genome Atlas Research Network et al. 2013). We classified chromosomes based on aneuploidy status: neutral non-aneuploid chromosomes, aneuploid whole chromosomes, or pq split chromosomes (Fig. 1A, 1B). Whole chromosome aneuploidy was further separated into Acrocentric Aneuploid Whole Chromosomes (AAWC), and Metacentric and submetacentric Aneuploid Whole Chromosomes (MAWC) (Supplementary Data 1).

**Figure 1:**
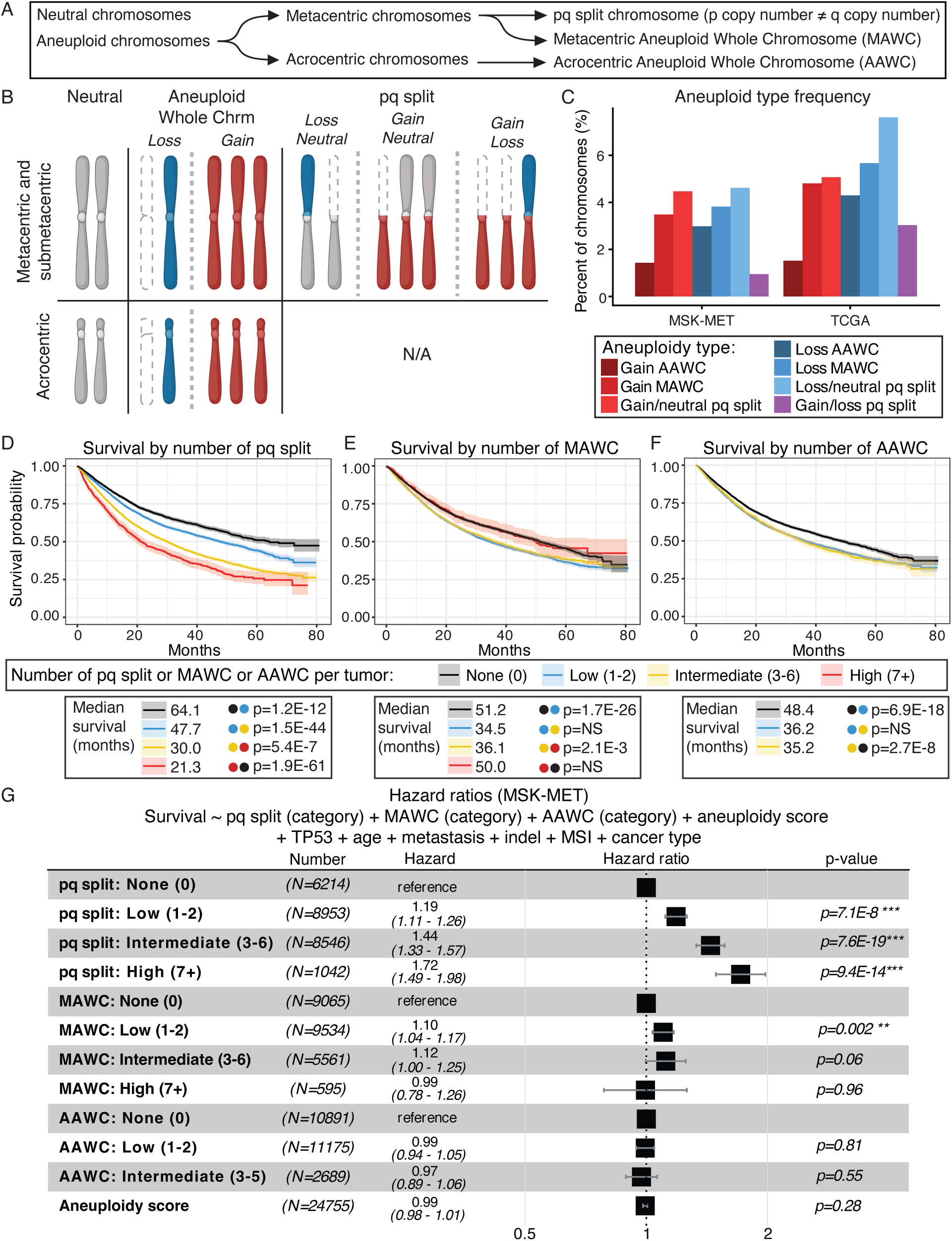
pq split chromosomes are associated with shorter patient survival than MAWC. A) Flowchart of chromosome subtypes: neutral vs aneuploid; metacentric vs acrocentric; pq split chromosomes (p arm copy number ≠ q arm copy number) vs whole chromosome aneuploidy. B) Schematic of chromosome types based on aneuploidy type, including non-aneuploid neutral chromosomes, aneuploid whole chromosomes, and pq split chromosomes. C) Percent of chromosomes that are aneuploid by type across two human cancer datasets (MSK-MET and TCGA). D-F) Survival curves for patients with tumors with a none (0), low (1-2), intermediate (3-6), or high (≥7) number of D) pq split chromosomes or E) MAWC or F) AAWC. P-values correspond to log-ranked survival differences between aneuploid types indicated by color, Bonferroni corrected. G) Hazard ratios calculated for pq split chromosome category, MAWC category, AAWC category, and aneuploidy score, correcting for sample type (primary/metastasis), *TP53* status, patient age, indel status, MSI status, and cancer type. Hazard ratios >1 correspond with shorter survival. Only aneuploid categories displayed. Figure displays MSK-MET cohort data unless otherwise indicated. *p<0.05, ***p<0.0005.

We found that chromosomes were more likely to be pq split than MAWC in human tumors (Fig. 1C). The median number of MAWC chromosomes per tumor is 1 in both datasets, and the median number of pq split chromosomes is 3 in MSK-MET and 2 in TCGA. While tumors were more likely to have a single MAWC than a single pq split chromosome (pq split:MAWC ratio=0.86), tumors were more likely to have 2 or more pq split chromosomes than 2 or more MAWC (pq split:MAWC ratios=1.07 to 2.26), indicating that pq split chromosomes were more common in highly aneuploid tumors (Supplementary Fig. S1A, S1B). The number of pq split chromosomes and MAWC positively correlated with each other (cor=0.14, p<1E-100), and both correlated with the overall aneuploidy score, as expected (Supplementary Fig. S1C-S1F).

We applied two different methods to uncover whether pq split and MAWC chromosomes were associated with differences in median survival. First, we explored whether pq split chromosomes had a greater negative impact on median survival compared to MAWC or AAWC in a dose-dependent manner. We stratified patient survival based on either the number of pq split chromosomes, MAWC, or AAWC: none (0), low (1-2), intermediate (3-6), and high (≥7). Since there are only 5 acrocentric chromosomes, there are no tumors in the high AAWC category. In the MSK-MET cohort, the median survival of patients decreased as the number of pq split chromosomes increased; tumors without pq split chromosomes had a median survival of 64.1 months as compared to 21.3 months for patients with a high number of pq split chromosomes (Fig. 1D). These trends were replicated in the TCGA dataset (Supplementary Fig. S1G). In contrast, an intermediate number of MAWC or AAWC showed no survival differences relative to low MAWC or AAWC, and a high number of MAWC was associated with longer median survival than an intermediate number of MAWC (Fig. 1E, 1F; Supplementary Fig. S1H, S1I).

Next, we wanted to account for multiple covariates that can influence patient survival. Thus, we performed a multivariate Cox regression to estimate the overall survival hazard ratio for each aneuploidy measurement (hazard ratios >1 indicate the factor is associated with shorter patient survival). The covariates included in the baseline model were: *TP53* mutation status, patient age, sample type (primary/metastasis), indel status, Microsatellite Instability (MSI) status, and cancer type (Fig. 1G, Supplementary Data 2, see Methods). Each level of pq splitting (low, intermediate, high) was associated with significantly worse survival than neutral tumors, and hazard ratios increased with increasing numbers of pq split chromosomes (HR = 1.19, 1.44, 1.72, respectively). In contrast, only low MAWC had a significant hazard ratio (HR=1.10). Analysis of the TCGA cohort showed similar aneuploid hazard patterns (Supplementary Fig. S1J, Supplementary Data 2).

To identify which aneuploidy measurement carried the most survival information, we compared Cox models built with different aneuploidy variables (Supplementary Data 2). In MSK-MET, adding pq split categories to our baseline (described above) improved model fit substantially (likelihood ratio χ² = 136, 3 df, p = 2E-29; Δ Concordance (ΔC) = 0.010). These improvements were far smaller when we instead added MAWC and AAWC categories (χ² = 30, 5 df, p = 2E-05; ΔC = 0.0013) or only the aneuploidy score (χ² = 30, 1 df, p = 3E-8; ΔC = 0.0018). Nested comparisons confirmed this pattern. Pq split categories improved fit even after accounting for MAWC, AAWC, and aneuploidy score (χ² = 68, 3 df, p = 1E-14), whereas MAWC and AAWC added little beyond pq split and aneuploidy score (χ² = 12, 5 df, p = 0.033). Combining all aneuploidy measures performed comparably to pq split categories alone after penalizing for model complexity (ΔAIC relative to covariates alone: 131.5 vs 130.2). Similarly, in TCGA, pq split categories outperformed all aneuploidy categories combined after penalizing for complexity (ΔAIC relative to covariates alone: 12.5 vs 7.8) (Supplementary Data 2).

Overall, these results indicate that pq split chromosomes account for most of the prognostic information carried by the different aneuploidy measures, and that pq split chromosomes are significantly associated with reduced patient survival.

### Factors associated with pq split chromosomes

Next, we investigated whether known aneuploidy-associated factors were associated with pq split count or the ratio between pq split and MAWC. We found that the pq split to MAWC ratio was significantly higher in *TP53*-mutant tumors (Fig. 2A), consistent with a model in which *TP53* loss-of-function permits the accumulation or tolerance of chromosomal alterations and/or the DNA double strand breaks needed to generate pq split chromosomes. Given that DNA double-strand break repair can generate small insertions and deletions (indels), we next investigated whether the presence of indels was associated with pq split chromosome counts; we found that tumors with at least one indel (≥1) had significantly more pq split chromosomes in TCGA tumor data (Fig. 2A). In contrast, indels were not significantly associated with more pq split chromosomes in the MSK-MET cohort, likely because the MSK-MET mutation data covers a smaller proportion of the genome (a panel of 493 genes, while TCGA sequencing covered 22,470 genes). Microsatellite Instable (MSI) tumors had fewer total aneuploid chromosomes and more MAWC than pq split chromosomes (Fig. 2A), consistent with previous reports that MSI tumors were less aneuploid(Taylor et al. 2018).

**Figure 2:**
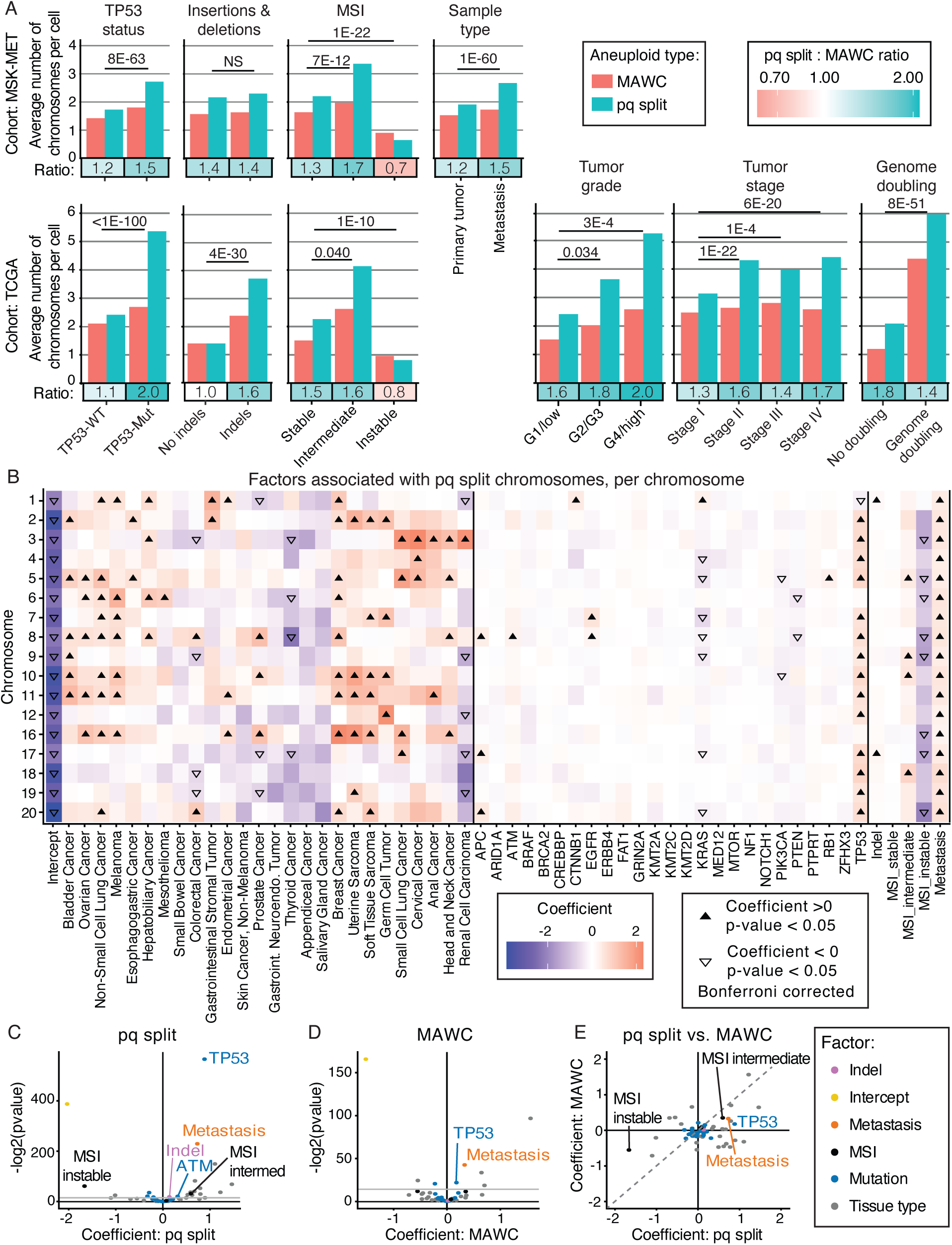
*TP53* mutations, metastasis, and MSI are associated with pq split chromosomes. A) The average number of (sub)metacentric aneuploid chromosomes per tumor in MSK-MET (upper panels) and TCGA (lower panels), stratified by *TP53* status, insertion and deletion (indel) status, Microsatellite Instability (MSI), sample type (primary/metastasis), tumor grade, tumor stage, and genome doubling status. The ratio of pq split chromosomes to MAWC is displayed below the x axis of each plot. P-values from log-ranked tests of the number of pq split and MAWC chromosomes per category. B) Heatmap of log transformed odds ratios from multivariate logistic regression analysis of pq split odds per (sub)metacentric chromosome. Significance (p<0.05 after Bonferroni correction) is indicated for increased (filled triangles) or decreased (hollow triangles) association with pq split chromosomes. C-E) The coefficients and p-values from a multivariate logistic regression for factors associated with C) >2 pq split chromosomes or D) >2 MAWC. Significance (p<0.05) after Bonferroni correction is indicated by the horizontal grey line. E) The coefficients per factors associated with pq split and MAWC plotted against each other. Dotted grey line indicates equal coefficient values. Figure displays MSK-MET cohort data unless otherwise indicated.

We then tested whether tumor aggressiveness was associated with pq split chromosomes. We found that metastasis samples had significantly higher pq split:MAWC ratios than primary tumors (p=1E-60) (Fig. 2A). In the TCGA cohort, which comprised almost entirely of primary tumor samples (96.6%), tumor aggressiveness was measured by tumor grade and tumor stage. We found that patients with higher grade tumors (G2/G3 and G4/high) had significantly higher pq split:MAWC ratios than patients with low grade (G1/low) tumors (Fig. 2A). Higher stage tumors also had higher pq split:MAWC ratios compared to stage I tumors (Fig. 2A), indicating that pq split chromosomes are more frequent in higher-grade and later-stage tumors. While there was a positive correlation between the number of pq split chromosomes and the total number of aneuploid arms (Supplementary Fig. S1D), we found a negative correlation between the log-transformed pq split:MAWC ratio and the fraction of genome altered (Supplementary Fig. S2A, see Methods), likely because the majority of pq split chromosomes have one neutral arm while both arms of a MAWC are aneuploid, so samples with more MAWC than pq split chromosomes may tend to have a higher fraction of the genome altered via aneuploidy. Finally, genome doubling was associated with an increased absolute number of pq split chromosomes but a significant decrease in the pq split:MAWC ratio (p=8E-51) (Fig. 2A), consistent with previous reports that genome-doubled tumors may tolerate whole chromosome gains and losses more than near-diploid cells (Prasad et al. 2022). We also found that the length of a chromosome positively correlated with the log-transformed pq split:MAWC ratio of that chromosome (i.e. longer chromosomes are more frequently pq split) (cor=0.51, Supplementary Fig. S2B).

Since pq split chromosomes co-occurred so frequently with metastasis samples and *TP53* mutations, and both factors are strongly associated with reduced survival, we considered whether pq split chromosomes were still associated with reduced survival when data were stratified by these factors. We found that a higher number of pq split chromosomes was associated with reduced survival and increased hazard ratios in both *TP53*-WT and *TP53*-mutant tumors (Supplementary Fig. S2C, Supplementary Data 2). Similarly, patients with a higher number of pq split chromosomes had progressively lower median survival and displayed higher hazard ratios in both primary tumors and metastasis sample types (Supplementary Fig. S2D, Supplementary Data 2). This further supports the hypothesis that, while pq split chromosomes significantly co-occurred with metastasis samples and *TP53* mutation, the number of pq split chromosomes were independently associated with reduced median survival.

To quantify independent contributions of multiple factors on pq split chromosomes, we performed multivariate logistic regression across each (sub)metacentric chromosome (see Methods). In addition to the base model described above, we included thirty of the top “cancer gene census” genes as described in Mendiratta et al. (2021)(Mendiratta et al. 2021). All thirty genes were reported in the TCGA cohort, but only twenty-five of these genes were in the MSK-IMPACT sequencing panel. In the MSK-MET cohort, metastasis samples were associated with significantly increased odds of pq splitting for every (sub)metacentric chromosome, and *TP53* mutation status was associated with an increased odds of pq splitting for most chromosomes (Fig. 2B). The exception was chromosome 1, where *TP53* mutation was associated with decreased odds of pq split. This is consistent with previous reports that *TP53*-WT tumors select for gain of 1q, likely because chromosome 1q encodes *MDM4*, a *TP53* inhibitor (Girish et al. 2023). MSI instable tumors had decreased odds of pq split for the majority of chromosomes. We observed similar trends in TCGA data (Supplementary Fig. S2E). Additionally, in TCGA cohort, genome doubling was associated with a significantly increased odds of pq splitting for all (sub)metacentric chromosomes.

To compare the relative contributions of these factors to pq split and MAWC, we performed multivariate logistic regression on tumor samples stratified by high pq split count (>2) and high MAWC count (>2) (Fig. 2C-E). Metastasis sample type and *TP53* mutation were significantly associated with both a high number of pq split chromosomes and a high number of MAWCs, though both factors had larger regression coefficients for pq split chromosomes than for MAWC (Fig. 2E). In TCGA cohort, *TP53* mutation was also more strongly associated high pq split count than with high MAWC, whereas genome doubling was more strongly associated with MAWC (Supplementary Fig. S2F-S2H). Together, these results indicate that metastasis samples and *TP53* mutations were associated with increased odds of a tumor having multiple pq split chromosomes, with a stronger association for pq split than for MAWC.

### Pq split chromosomes are associated with reduced survival when stratified by tumor type

We asked whether pq split chromosomes were associated with reduced median survival across all cancer types, or whether it was restricted to a subset of tumors. Specifically, we wondered whether pq split chromosomes were still associated with reduced survival in cancer types that typically contain more MAWC than pq split chromosomes, such as in renal cancer and colorectal cancer.

We calculated the average number of pq split and MAWC chromosomes per tumor type, as well as the ratio between pq split and MAWC (Fig. 3A, Supplementary Fig. S3A) and found that the majority of tumor types had more pq split chromosomes than MAWC (20/27). Uterine, breast, and cervical cancers showed the highest pq split:MAWC ratios, whereas appendiceal cancer and renal cell carcinoma had the lowest. Next, we compared median survival between patients with intermediate/high (>2) vs low/none (≤2) pq split chromosomes (subsequently referred to as high vs low) per cancer type (Fig. 3B, 3C, Supplementary Fig. S3B, S3C) and calculated the survival hazard ratio associated with high (>2) pq split chromosomes (Fig. 3D, Supplementary Fig. S3D). The majority of cancer types showed lower median survival (21/27) and hazard ratios >1 (21/27) for patients with tumors with a high number of pq split chromosomes. Unexpectedly, there was no significant correlation between the pq split:MAWC ratio and median difference in survival for patients with high vs low pq split tumors (p=0.15), nor for high vs low MAWC tumors (p=0.75). These data show that, irrespective of the ratio of pq split to whole chromosome aneuploidy, high pq split burden in tumors is significantly associated with reduced patient survival.

**Figure 3:**
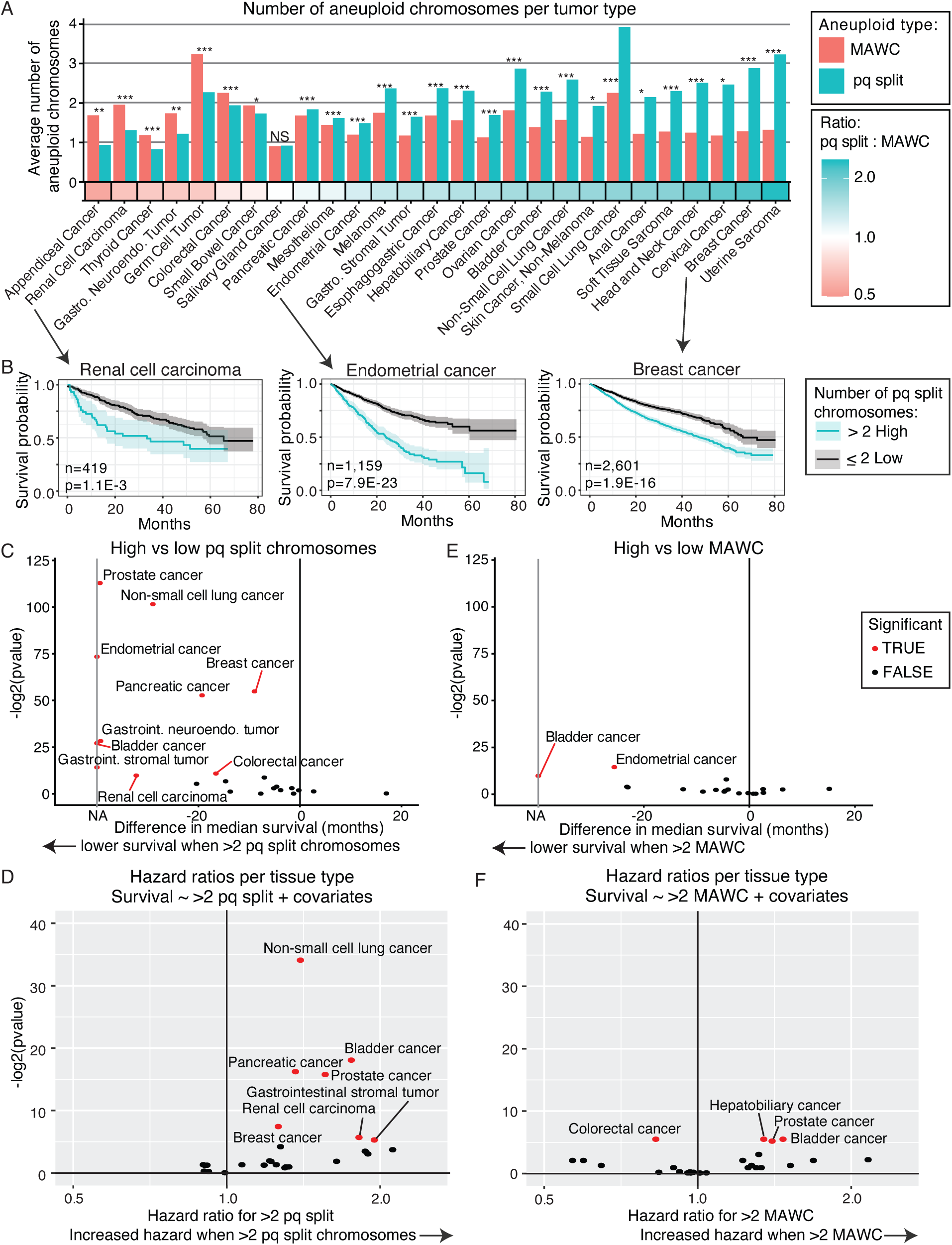
Across multiple cancer types, high pq splitting is associated with lower patient survival. A) The average number of pq split and MAWC for each tumor type sorted by pq split:MAWC ratio. P-values from chi-square tests comparing pq split and MAWC counts per tissue type relative to pq split and MAWC counts across all tissues. B) Tumor type survival curves by high (>2) or low (≤2) pq split category with corresponding p-values for median survival. C) Per tumor type, difference in median survival between patients with high (>2) vs low (≤2) pq split chromosomes. Negative differences indicate that high pq split chromosomes are associated with reduced patient survival. Significant differences (p<0.05 after Bonferroni correction) are indicated in red. D) Per tumor type, hazard ratios for patients with high (>2) pq split with covariates for *TP53* status, sample type (primary/metastasis), patient age, indel status, and MSI status. Significant differences (p<0.05 after Bonferroni correction) are indicated in red. E) Survival difference for high vs low MAWC (as in panel C). F) Hazard ratio for high vs low MAWC (as in panel D). Figure displays MSK-MET cohort data. P-values: *<0.05, **<0.005, ***<0.0005

In contrast, when we measured the average difference in survival between patients with high (>2) vs low (≤2) MAWC, only two cancer types (bladder and endometrial) showed a significant decrease in survival (Fig. 3E), and both of these had more significant differences in survival when they contained a high number of pq split chromosomes. High MAWC only displayed a significant positive hazard ratio in hepatobiliary, bladder, and prostate cancers (Fig. 3F). Similarly, in the TCGA cohort, high MAWC was associated with a significantly increased hazard in only one cancer type: gliomas (Supplementary Fig. S3E, S3F). These findings indicate that a high number of pq split chromosomes are associated with poor prognosis across the majority of cancer types, more so than a high number of MAWC.

### Pq split chromosomes exhibit a stronger association with reduced survival than MAWC for most chromosomes

Having established that a high number of pq split chromosomes was associated with reduced survival across cancer types, we next asked whether all chromosomes were associated with greater survival hazard when pq split or if this was driven by a subset of chromosomes. For each (sub)metacentric chromosome, we calculated the median survival associated with neutral, pq split, and MAWC, and found that for the majority of (sub)metacentric chromosomes, pq split was associated with a shorter median survival than neutral or MAWC (Fig. 4A-4C, Supplementary Fig. S4A-S4C).

**Figure 4:**
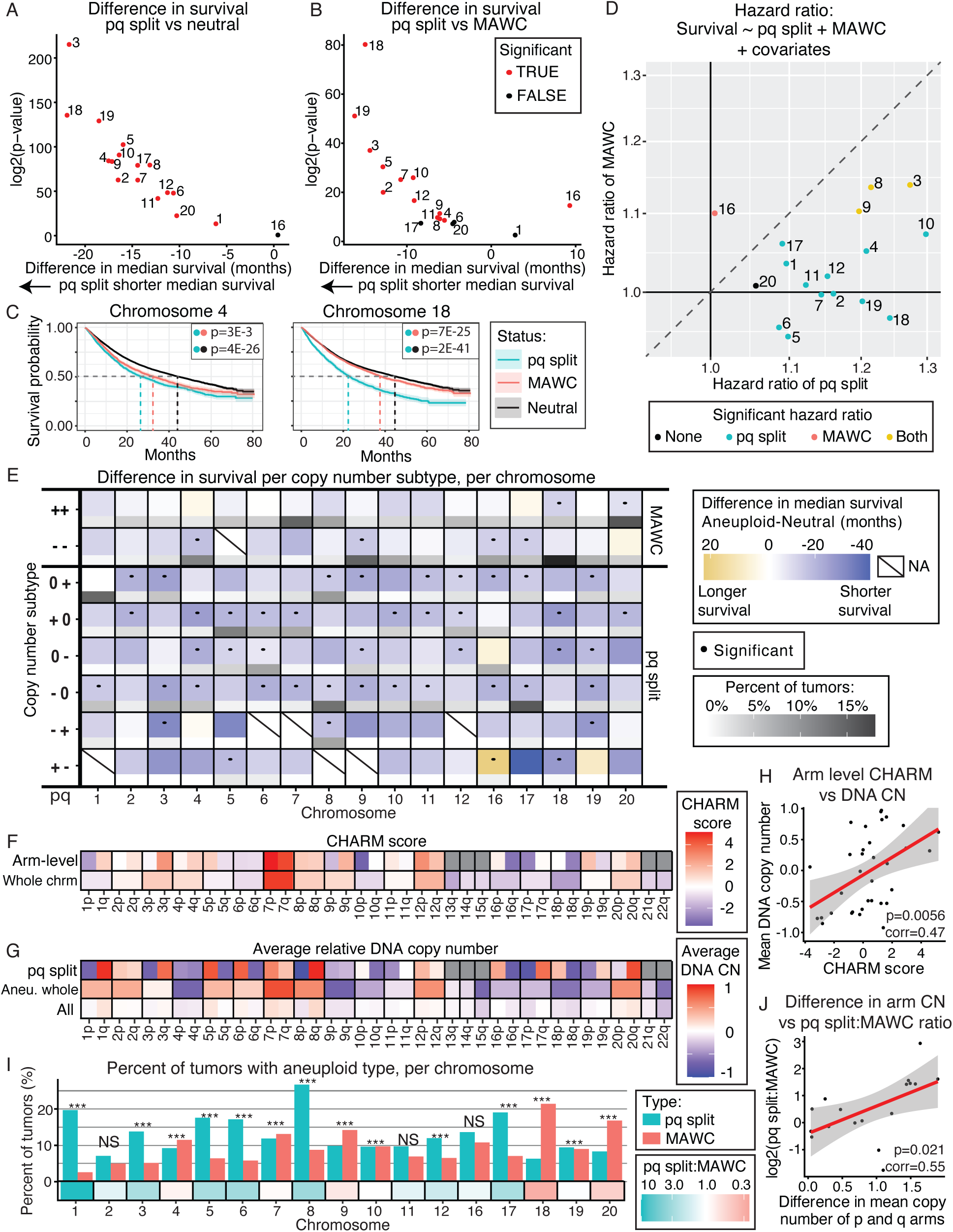
For most chromosomes, pq split is associated with lower median survival than MAWC. A-B) Difference in median survival and corresponding p-value between patients with A) pq split vs a neutral chromosome, or B) pq split vs MAWC. Significant differences (p<0.05 after Bonferroni correction) are labeled in red. C) Survival curves for patients with neutral copy number, pq split, or MAWC for chromosome 4 (left) and 18 (right). Median survival per chromosome type indicated with a dotted line. D) Hazard ratios of pq split or MAWC chromosomes relative to a neutral copy of that chromosome, per chromosome. Covariates include *TP53* status, patient age, sample type (primary/metastasis), indel status, MSI status, and tumor type. Chromosomes with significant (p<0.05 after Benjamini-Hochberg correction) hazard ratios for pq split chromosomes, MAWC, or both are labeled. E) The difference in median survival between patients with indicated copy number subtype and patients with a neutral chromosome (longer survival, yellow; shorter survival, purple). Black diagonal lines indicate that there are no tumors in that subgroup or median survival could not be calculated for the chromosome subtype as greater than 50% of patients survived. A black dot indicates the copy number subtype has significantly different survival from neutral (p<0.05 after Bonferroni correction). The lower greyscale bar displays the percent of tumors with the indicated copy number subtype. F) CHARM scores, based on the relative number of oncogenes and tumor suppressors located on each chromosome or chromosome arm, where a high score indicates an expected pro-growth net result. G) Average relative chromosome arm copy number in: arms in pq split chromosomes (top row), arms that are AAWC or MAWC for that chromosome (middle row), or all chromosomes (bottom row). Where “+1” indicates all tumors have a gain for that chromosome arm, and “-1” indicates all tumors have a loss. H) Pearson correlation between the arm level CHARM scores and the average relative DNA copy number per pq split chromosome arm. I) Percent of tumors with a pq split chromosome or MAWC, per chromosome. The pq split to MAWC ratio is indicated below the bar plot. Chi-squared p-values comparing pq split and MAWC counts per chromosome to total counts. J) Pearson correlation between the difference in mean DNA copy number between the p and q arms of a chromosomes versus the log2 pq split:MAWC ratio. Figure displays MSK-MET cohort data and CHARM scores (Davoli et al. 2013). P-values: *<0.05, **< 0.005, ***<0.0005

Since median survival might be influenced by factors associated with pq split chromosomes, we also calculated hazard ratios for the aneuploidy state of each (sub)metacentric chromosome, adjusting for covariates. For most individual chromosomes, pq split was significantly associated with a worse prognosis (hazard ratio >1) and had a higher hazard ratio than MAWC (Fig. 4D, Supplementary Data 3). In the MSK-MET cohort, chromosome 16 was the only exception, with a higher hazard ratio for MAWC than for pq split. In the TCGA cohort, most chromosomes also had a higher hazard ratio for pq split than for MAWC (Supplementary Fig. S4D). Overall, most pq split chromosomes were associated with shorter median survival and higher hazard ratios than their neutral or MAWC counterparts.

We next asked whether the survival difference between pq split and MAWC was the same in *TP53*-WT and *TP53*-mutant tumors. For almost every chromosomes (15/17 in MSK-MET and 17/17 in TCGA), this difference was more negative in *TP53*-WT tumors than in *TP53*-mutant tumors (Supplementary Fig. S4E). Thus, although pq split chromosomes are less likely to occur in *TP53*-WT tumors, when they do occur, they are associated with a larger reduction in median survival relative to MAWC than in *TP53*-mutant tumors.

Next, we investigated which combination of p and q arm aneuploidy was associated with the greatest reduction in median survival per chromosome. We tested each gain(+)/neutral (0)/loss(-) combination for p and q chromosome arms. The gain/neutral/loss status for each arm is indicated sequentially for p and q. For example, copy number subtype “-+” indicates a chromosome with a p arm loss and q arm gain. We calculated the difference in median survival for each copy number subtype relative to patients with a neutral chromosome copy number for each (sub)metacentric chromosome (Fig. 4E). Each (sub)metacentric chromosome has at least one pq split copy number subtype associated with a greater reduction in median survival than their MAWC copy number subtypes. For example, while the loss of chromosome 9 “- -” was significantly associated with lower median survival than tumors with neutral chromosome 9, subtypes “0+”, “-0”, and “-+” showed an even greater reductions in median survival (Fig. 4E). Even chromosomes that generally gain copies of both arms (2, 7, and 12) or generally lose copies of both arms (4 and 9) had at least one pq split copy number subtype with lower median survival than the MAWC copy number subtypes. Analysis of the TCGA cohort independently demonstrated similar results (Supplementary Fig. S4F). While not all pq split forms were associated with lower survival than MAWCs, all (sub)metacentric chromosomes had at least one pq split copy number subtype associated with a lower survival than a whole chromosome gain or loss of that chromosome.

We hypothesized that chromosomes whose p and q arms experienced opposing selective pressures would be more likely to be pq split. To investigate this, we used the Chromosome Arm (CHARM) scores from Davoli et al. (2013)(Davoli et al. 2013) to estimate net growth effects of copy number changes (Fig. 4F). These CHARM scores were calculated based on the relative number of oncogenes and tumor suppressors located on the chromosome or chromosome arm, where high CHARM scores corresponded to an estimated pro-growth effect. While the exact growth effects of chromosome copy number changes is an ongoing field of study, CHARM scores provide a framework to estimate the potential survival benefits and detriments of chromosome arm copy number changes. We calculated the average relative copy number for all chromosomes, aneuploid whole chromosomes, and pq split chromosomes (Fig. 4G, Supplementary Fig. S4G) and found a significant correlation between CHARM scores and average chromosome copy number in pq split chromosomes (Fig. 4H, p=0.0056, Pearson correlation=0.47, Supplementary Fig. S4H); these findings are consistent with the hypothesis that oncogene and tumor suppressor gene copy numbers affect cell growth and contribute to chromosome arm level selection pressures in tumors.

Next, we explored whether chromosomes with opposite arm level gains or losses were more likely to be pq split. To address this, we calculated the pq split:MAWC ratio and frequency for each chromosome (Fig. 4I, Supplementary Fig. S4I). We found a significant correlation between the difference in mean arm copy number of the p and q arms of a chromosome and the log transformed pq split:MAWC ratio of that chromosome (Fig. 4J, p=0.0091, Pearson correlation=0.61, Supplementary Fig. S4J). Overall, we found that the ratio between oncogenes and tumor suppressor genes on a chromosome arm was associated with arm-level copy number selection, and chromosomes with opposite arm level selection for the p and q arms were more likely to be pq split.

### Brain tumor subtypes are associated with specific pq splitting patterns

While we find that pq split is associated with lower median survival for most chromosomes and tissue types, we set out to identify significant exceptions. To this end, we calculated the difference in median survival between MAWC and pq split versions of each chromosome stratified by tumor type. In the TCGA cohort we found that, in contrast to almost all other tumor types, brain cancers (gliomas and glioblastomas) had several chromosomes where MAWC was associated with lower survival than pq split: chromosomes 1, 10, and 19 (Supplementary Fig. S5A). In non-brain cancers, pq split chromosomes 1, 10 and 19 were associated with lower survival than MAWC (Supplementary Fig. S5B-S5D). These chromosomes were also frequently aneuploid in TCGA brain tumor samples: chromosome 1 (24%), chromosome 10 (57%), and chromosome 19 (40%). Unlike TCGA, the MSK-MET cohort did not contain primary brain cancer samples, hence brain tumor associations could not be identified in MSK-MET.

Improved survival in patients with tumors with pq split of chromosomes 1 and 19 is consistent with the longer median survival of oligodendroglioma, a glioma subtype that is defined by *IDH1* mutation and 1p/19q codeletion, relative to other glioma subtypes (Weller et al. 2024). As expected, all oligodendroglioma samples in the TCGA cohort contained a pq split for chromosomes 1 and 19. Similarly, whole chromosome 10 loss is a known negative prognostic marker in high grade gliomas and is enriched in glioblastoma(Balesaria et al. 1999). We stratified the brain cancer samples into the four tumor subtypes (glioblastoma, *IDH1*-WT glioma, oligodendroglioma, and astrocytoma) and confirmed that oligodendroglioma had the longest median survival in our dataset (Supplementary Fig. S5E). Next, we calculated the pq split and MAWC hazard ratios per (sub)metacentric chromosome in brain tumors and in non-brain tumors separately, adjusting for brain cancer subtype (Supplementary Fig. S5F, S5G, Supplementary Data 3). After correcting for glioma subtype, pq split chromosomes 1, 10, and 19 were no longer associated with a significant hazard ratio in brain cancers (Supplementary Fig. S5F), indicating that the apparent survival benefit of these pq split chromosomes reflected subtype composition. In non-brain tumors, all pq split chromosomes showed a higher hazard ratio than their corresponding MAWC for every chromosome (Supplementary Fig. S5G).

### Pq split 16 is associated with higher median survival than MAWC 16 in ductal breast cancer

In the MSK-MET cohort, we found that breast cancers with pq split chromosome 16 were associated with significantly longer patient survival than those with MAWC 16 (Fig. 5A); this is in contrast to the trends seen for the vast majority of chromosomes and tumor types (Fig. 4D). We re-calculated the Cox model hazard ratios for chromosome 16 aneuploidy without breast cancer samples and found that pq split 16 has a significant hazard ratio >1 (Fig. 5B). Survival curves showed that pq split 16 was associated with significantly longer median survival in breast cancer patients and shorter median survival in non-breast cancer patients (Fig. 5C). Similarly, in the TCGA cohort, pq split 16 was associated with shorter median survival in patients with non-breast cancers (Supplementary Fig. S5H).

**Figure 5:**
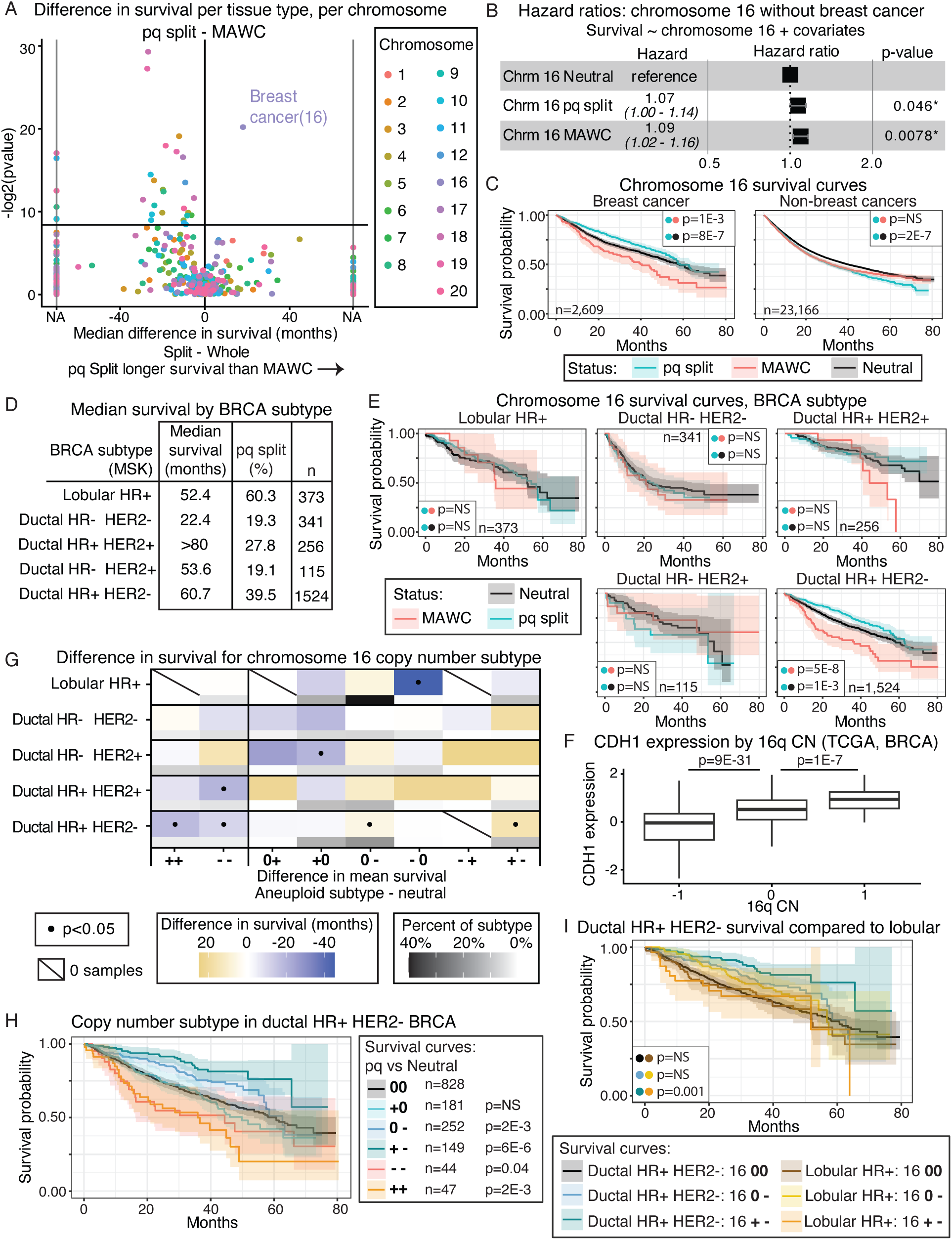
Pq split chromosome 16 is associated with longer median survival in ductal breast cancer. A) Difference in median survival between patients with pq split and MAWC chromosomes, per chromosome and cancer type. Horizontal line indicates significance threshold after Bonferroni correction for number of chromosomes. B) Hazard ratios and p-values for chromosome 16 aneuploidy type, controlling for *TP53* mutation, patient age, indel status, MSI status, sample type (primary/metastasis), and tissue type after removing breast cancer samples. C) Survival curves for patients with breast cancer (left) or other cancer types (right) by chromosome 16 status. D) Breast cancer patient median survival, percent of tumors with pq split chromosome 16, and sample number per morpho-molecular subtype. HER2-negative (HER2-) indicates tumors with no/little HER2 expression while hormone receptor-negative (HR-) indicates tumors lacking both estrogen receptor and progesterone receptor expression. E) Survival curves for each breast cancer molecular subtype, stratified by chromosome 16 status. F) *CDH1* gene expression by 16q relative DNA copy number in breast cancer patients (TCGA data). P-values from two-sided t-test. G) The difference in median survival between patients with indicated copy number subtype and patients with a neutral chromosome (longer survival, yellow; shorter survival, purple). Black dashes indicate there were no tumors with that subtype. A black dot indicates significantly different survival (p<0.05 after Bonferroni correction). The percentage of tumors with the indicated subtype is shown as a greyscale bar at the bottom of the cell. H) Survival curves for chromosome 16 subtypes in HR+ HER2- ductal breast cancer. I) Survival curves comparing chromosome 16 subtypes in HR+ HER2- ductal and lobular breast cancer subtypes. Figure displays MSK-MET cohort data unless otherwise indicated.

Next, we considered whether increased survival of patients with pq split 16 tumors was due to them being over-represented in a breast cancer subtype with longer median survival. We therefore stratified breast tumors by histological subtype (lobular or ductal) and considered hormone receptor (HR; estrogen and progesterone) and human epidermal growth factor receptor 2 (HER2) expression status. We found that triple negative breast cancer (HR- HER2-) had relatively low rates of pq split chromosome 16 (19.3%) and, as expected, the shortest median survival (22.4 months). In contrast, lobular breast cancer and ductal HR+ HER2- tumors had longer median survival (52.4 and 60.7 months, respectively) and higher frequency of pq split 16 (60.3% and 39.5%) (Fig. 5D). However, when we calculated the subtype-corrected hazard ratios, we found that pq split 16 was still associated with longer survival (hazard ratio 0.87) in breast cancer patients even when correcting for histological and molecular subtype (Supplementary Data 3), implicating pq split 16 as an independent prognostic factor in addition to morpho-molecular subtyping. Additionally, when we stratified the data by breast cancer subtype, we found that pq split 16 was significantly associated with increased survival in HR+ HER2- ductal breast cancer (Fig. 5E). In sum, the lower frequency of pq split 16 in triple negative breast cancers does not fully explain the increased median survival of pq split 16.

Loss of 16q is a well-established feature of low grade breast cancers, which typically have longer median survival (Bürger et al. 2013). In contrast to triple negative or HER2 enriched breast cancers, 16q loss is a marker for the luminal route of breast cancer evolution defined by reduced e-cadherin expression, maintained estrogen receptor expression (ER+), and lobular or low grade ductal breast cancer subtypes (Bürger et al. 2013; Natrajan et al. 2009). *CDH1*, which encodes e-cadherin, is located on chromosome 16q, and breast cancers with loss of chromosome 16q had significantly lower *CDH1* expression in the TCGA cohort (Fig. 5F). We therefore asked whether the directionality of pq splitting was consistent with 16q loss. Within each breast cancer subtype, we calculated the difference in median survival between pq copy number subtypes. The only pq split chromosome 16 copy number subtypes significantly associated with longer survival were 16q-loss subtypes (“0-” and “+-”) in HR+ HER2- ductal breast cancer (Fig. 5G, 5H), of which 16p-gain 16q-loss (“+-”) had the longest median survival. Other ductal subtypes with 16q loss showed a trend toward longer survival, but these differences did not reach significance (Fig. 5G), potentially due to small sample sizes. Notably, not all forms of 16q loss were associated with increased survival, as whole chromosome 16 loss (“- -”) was significantly associated with a lower median survival. This demonstrates that it was not simply the loss of 16q which was associated with increased survival and the luminal route of breast cancer evolution, but pq splitting resulting in 16q loss in the absence of concurrent 16p loss.

As a final analysis, we asked whether HR+ HER2- ductal breast cancers with pq split chromosome 16 showed the same survival trends as lobular cancers with the same pq split, particularly because 16q loss contributes to lobular breast cancer pathogenesis(Li, Joshua J.X. and Tse, Gary M. 2021; WHO Classification of Tumours Editorial Board 2019). Among pq split 16 “+-” HR+ HER2- ductal breast cancers, patients had significantly longer median survival than patients with corresponding 16 “+-” lobular breast cancers (Fig. 5I). This suggests that the increased survival associated with pq split 16q loss is specific to ductal breast cancer.

## Discussion

Aneuploidy in cancer is typically quantified as either the genome-wide sum of chromosome arm copy number changes or the fraction of genome altered. These measurements implicitly treat whole chromosome alterations and pq split chromosomes (p arm copy number ≠ q arm copy number) as interchangeable forms of aneuploidy. We find that these different aneuploid chromosome states have divergent associations with patient survival. Across cancer types and individual chromosomes, pq split chromosomes almost universally displayed a stronger association with lower survival than aneuploid whole chromosomes. Importantly, we find similar trends across two independent patient cohorts: the TCGA cohort which is largely composed of primary tumors, and the MSK-MET cohort which is largely composed of patients with metastatic cancer, indicating that these associations hold true for both primary tumors and metastases.

A higher number of pq split chromosomes was associated with progressively shorter median patient survival. Conversely, while tumor samples with one or two MAWCs were associated with significantly reduced survival, additional MAWC chromosomes were not associated with progressive decreases in median patient survival. We propose several factors contributing to these survival trends. Aneuploidy is known to induce cellular stress (Zhu et al. 2018), and whole chromosome gains generally impose a growth deficit *in vitro*(Sheltzer et al. 2017; Weaver and Cleveland 2006; Williams et al. 2008). Pq split chromosomes, as opposed to (sub)Metacentric Aneuploid Whole Chromosomes (MAWCs), may alter the gene dosages that are beneficial to growth and survival while minimizing the effects of aneuploidy-induced stress. Tumors may tolerate more pq split chromosomes than MAWC before aneuploid stressors outweigh the growth benefits of the oncogene and tumor suppressor gene dosage changes. Additionally, most (sub)metacentric chromosomes have inverse positive/negative CHARM scores and gain/loss selection trends across the p and q arms, indicating that cancers preferentially select for the gain of one and loss of the other arm within most (sub)metacentric chromosomes. When the p and q arms have different selective pressures, pq split chromosomes provide a mechanism for the cell to select for the advantageous copy number change in one arm while avoiding the disadvantageous copy number changes for the other arm.

We considered whether MAWCs were associated with lower median survival in tumor types with more MAWC than pq split chromosomes, since these tumor types might preferentially select for MAWC. Our analysis shows this was not the case because the presence of a high number of pq split chromosomes was associated with reduced patient survival across cancer types with both high and low pq split:MAWC ratios, while a high number of MAWC was rarely associated with reduced patient survival. These data suggest that high MAWC frequency does not necessarily imply a MAWC tumor fitness advantage over pq split chromosomes. The high number of MAWC found in cancer types with low pq split:MAWC ratios may therefore reflect the molecular mechanisms by which these tumors acquire aneuploidy rather than preferential selection for whole-chromosome alterations.

While the majority of chromosomes and cancer types were associated with reduced survival when pq split, there were a few exceptions such as chromosomes 1 and 19 in gliomas and chromosome 16 in breast cancers. Most of these outliers can be attributed to cancer subtype specific survival differences: pq split 1 and 19 being strongly enriched in oligodendroglioma and pq split 16 being enriched in the luminal route of breast cancer evolution.

This study analyzes two large published tumor datasets and identifies correlations but does not address causation. Additionally, since this study investigates survival differences in MSK-MET and TCGA human tumor cohorts, it is limited by samples within those datasets. Thus, not all cancers are represented equally, which may skew results or limit significance. Finally, while this study highlights specific tissue-chromosome instances where pq split chromosomes are not associated with shorter median survival than MAWC, there may be additional tissue and/or chromosome specific exceptions that were not identified in this pan-cancer analysis due to limited representation.

Our analysis reveals that pq split chromosomes are more strongly associated with shorter patient survival than whole aneuploid chromosomes across the majority of chromosomes and tumor types. These findings raise the possibility that incorporating pq split quantification into genomic analysis of tumors in clinical practice could improve the accuracy of patient prognostication for precision medicine.

## Methods

### MSK-MET data

MSK-MET data were downloaded from cBioPortal(Cerami et al. 2012; De Bruijn et al. 2023; Gao et al. 2013). The MSK-MET cohort includes 25,775 samples from 27 tumor types, is a mix of samples from metastatic and non-metastatic patients (83.6% of patients are metastatic and 39% of samples are from metastasis). Data originated from the Memorial Sloan Kettering – Metastatic Events and Tropisms dataset (MSK-MET)(Nguyen et al. 2022) and falls under a Creative Commons BY-NC-ND 4.0 license. Data includes patient metadata, tumor metadata, and tumor mutation calls for a panel of 493 cancer-related genes (MSK-IMPACT, Mutation Annotation Format)(Cheng et al. 2015). MSK-MET arm level copy number calls were generated by Shukla et al. (2020)(Shukla et al. 2020), and were downloaded from https://github.com/sheltzer-lab/aneuploidy-addictions/(Girish et al. 2023). Chromosome arms were considered gained or lost if ≥ 90% of the arm was gained or lost; all other arms were classified as neutral.

### TCGA data

The results published here are in whole or part based upon data generated by The Cancer Genome Atlas (TCGA) Research Network: https://www.cancer.gov/tcga(Liu et al. 2018; Cancer Genome Atlas Research Network et al. 2013; Ellrott et al. 2018). TCGA data includes patient metadata, tumor metadata, and gene mutation data for 22,470 genes (Mutation Annotation Format data merged across TCGA studies, from whole exome sequencing (WXS)). TCGA sample data contains 10,967 samples from 30 tumor types, 10,522 of which had aneuploid data available. TCGA data included 1,106 brain cancer tumor samples, and consists almost entirely of primary tumor samples (96.6%). TCGA aneuploidy data were downloaded from Taylor, A. M. et al. (2018)(Taylor et al. 2018). Chromosome arms were considered gained or lost if ≥ 80% of the arm was gained or lost, and all other arms were considered neutral. Alternative methods of analyzing TCGA arm copy number thresholds are described in the Supplementary Methods.

### Determining neutral, pq split, MAWC, and AAWC categories

To determine if a (sub)metacentric chromosome was neutral, Metacentric or submetacentric Aneuploid Whole Chromosomes (MAWC), or pq split, we merged the relative chromosome copy number of the p and q arms per (sub)metacentric chromosome to get the copy number subtype. For each chromosome, the p arm and q arm gain(+)/neutral (0)/loss(-) combination was indicated sequentially for p and q. For example, copy number subtype “-+” indicates a chromosome with a p arm loss and q arm gain. We then categorized these copy number subtypes into neutral (“00”), MAWC (“++”, “- -”), and pq split (“0+”, “+0”, “0-”, “-0”, “+-”, “-+”) categories. For acrocentric chromosomes (chromosomes 13, 14, 15, 21 and 22), the DNA copy number of the q arm was classified as neutral (“0”) or Acrocentric Aneuploid Whole Chromosomes (AAWC) (“+”, “-”). Sex chromosomes (X and Y) were excluded from the analysis. The “low” vs “high” pq split chromosome cutoff used in logistic regression analysis and the difference in median survival analysis was set at ≤2 and ≥3 because the median number of pq split chromosomes in MSK-MET was 3. The “none”, “low”, “intermediate”, and “high” pq split, MAWC, and AAWC categories used in survival curves were chosen to be 0, 1-2, 3-6, and ≥7 to keep the number of pq split tumors to be approximately equal between none, low, and intermediate categories. Additionally, the two lowest categories (“none” and “low”) and the two highest (“intermediate” and “high”) categories coincide with the low vs high cutoff of ≤2 described above.

### Cancer driver mutation status

Thirty cancer driver genes were included in logistic regression modelling. These included the top 20 “cancer gene census” genes from Mendiratta et al. (2021)(Mendiratta et al. 2021), and an additional 10 from the top fifty genes. The following genes were included: *APC, ARID1A, ATM, BRAF, BRCA2, CREBBP, CTNNB1, EGFR, ERBB4, FAT1, FAT4, GRIN2A, KMT2A, KMT2C, KMT2D, KRAS, LRP1B, MED12, MTOR, NF1, NOTCH1, PIK3CA, PDE4DIP, PTEN, PTPRT, RB1, TRRAP, UBR5, ZFHX3*, and *TP53*. Genes were classified as mutated if one or more non-synonymous mutations occurred in that gene (excluding variants with no or low impact: silent, intron, 5’UTR, 3’flank, 5’flank, 3’UTR, IGR, or RNA). All genes were evaluated in the TCGA cohort, however five were not represented in the MSK-IMPACT panel and therefore could not be evaluated in that cohort (*LRP1B, FAT4, PDE4DIP, TRRAP,* and *UBR5*).

### Pq split covariates

“*TP53* status” was based on MSK and TCGA mutation data. *TP53* was considered mutated if one or more non-synonymous mutations occurred in that gene (excluding variants with no or low impact: silent, intron, 5’UTR, 3’flank, 5’flank, 3’UTR, IGR, or RNA). Indel status was based on the presence of insertion and deletion mutations in MSK-MET and TCGA mutation files, and the indel status cutoff was set at ≥1. Patient age and tumor type per sample was retrieved from the cohort metadata. MSI status was retrieved from “MSI Type” in MSK-MET data (“Stable”, “Indeterminate”, “Instable”), and MSI categories were assigned for TCGA data based in “MSI_SENSOR_SCORE”, with “stable” sample having a score of 0, “intermediate” between 0-10, and “instable” >10. Sample type (primary/metastasis) categories were retrieved from MSK-MET metadata “sample type”. Tumor grade (“GRADE”) and tumor stage (“AJCC_ PATHOLOGIC _TUMOR_ STAGE”) data was retrieved from TCGA metadata; these factors were not reported in MSK-MET metadata. Genome doubling information for TCGA was retrieved from TCGA aneuploidy data (“Genome_doublings”), where one or more genome doubling was considered “genome doubled”; genome doubling was not reported in MSK-MET.

### Chromosome length

Chromosome lengths were retrieved from NIH Human Genome Assembly (GRCh38.p14). Chromosome length was correlated with the log2 transformed pq split:MAWC ratio for that chromosome. Pearson correlation was performed on the merged MSK-MET and TCGA cohort data.

### Cox hazard model comparison

To test whether the pq split, MAWC, AAWC, and aneuploidy score categories explain survival beyond the covariates, we compared nested Cox proportional hazards models fit to the same set of tumors using a likelihood ratio test (anova() on coxph() objects, survival v3.8-6), and the Harell’s concordance was measured by concordance(). The reduced covariate model included age at sequencing, indel status, MSI status, and stratified on sample type (primary/metastasis), *TP53* mutation status, and cancer type. The full model added the aneuploidy score, and pq split, MAWC and AAWC category variables (none, low, intermediate, high, as defined above). The same analysis was repeated in the TCGA cohort with genome doubling and tumor stage as additional covariates and without sample type (primary/metastasis) as a covariate, as those covariates were available for the TCGA cohort. *TP53* mutation status, cancer type, and sample type (primary/metastasis) violated proportional hazards, so they were included as strata. Models were compared using identical covariates in each pair. For chromosome specific hazard ratios, p-values were adjusted for multiple testing using the Benjamini-Hochberg correction.

### Logistic regression models

Multivariate logistic regression models were used to calculate the co-occurrence coefficient between a specific chromosome being pq split or MAWC and several potential contributing factors. The logistic regression was calculated per (sub)metacentric chromosome, and for tumors with high (>2) pq split or MAWC. The covariate factors included mutation status for 30 cancer-associated genes (see Methods: Cancer driver mutation status), tumor type, indel status, MSI status, sample type (primary/metastasis) (for MSK-MET), genome doubling (for TCGA data), tumor stage (for TCGA data), and high tumor grade (for TCGA data). Pancreatic cancer was set as the reference because it had near equal ratios of pq split and MAWC chromosomes (ratio = 0.04), which provides a neutral baseline for interpreting the other cancer types. The multivariate logistic regression was calculated using glm() with binomial family distribution from base R.

### Survival analysis

Survival curves, median survival, and p-values corresponding to the chi-square statistic were calculated using survival (v3.8-6), ggsurvfit (v1.2.0), and survminer (v0.5.2) using metadata from MSK-MET and TCGA cohorts. In MSK-MET, survival was measured from “Overall Survival (months)” while censoring “OS_CENSOR” of 1 (deceased), and in TCGA as “OS_MONTHS” while censoring “OS_CENSOR” of 1 (deceased). For survival curves comparing multiple aneuploidy categories (none, low, intermediate, and high), p-values were adjusted for multiple comparisons using Bonferroni correction.

### Hazard ratio

Hazard ratios were estimated using Cox proportional hazard regression. Hazard parameters are indicated per test, and could include continuous variables age (in years), and aneuploidy score (sum of all aneuploid arms), as well as categorical variables pq split category, MAWC category, AAWC category, *TP53* mutation (1= mutation), sample type (primary/metastasis) (sample is a metastasis = 1), genome doubling category (1 = genome doubled), indel (1= insertion or deletion is present (≥1)), tumor stage (stage as listed in TCGA dataset), chromosome aneuploidy type (pq split, MAWC, or neutral), and samples were categorized by cancer type (MSK= “Cancer Type”, TCGA= “CANCER_TYPE”) or subtype (MSK= “Cancer Type Detailed”). Brain cancer subtypes were determined by reported cancer type (glioma or glioblastoma) as well as *IDH* mutation status, and 1p/19q co-deletion. Tumor stage and genome doubling data were only available for the TCGA cohort, while sample type (primary/metastasis) was only used for MSK-MET cohort data. When hazard ratios were calculated for chromosomes or cancer type, a Cox model was calculated for each chromosome or cancer type individually.

### Fraction of Genome Altered (FGA)

The fraction of genome altered was calculated per sample based on arm-level aneuploidy calls in both cohorts. Each autosomal chromosome arm was scored as aneuploid (1) or not aneuploid (0). Each chromosome arm was given a weighted score calculated by taking the length of each chromosome arm (in millions of bp, reference genome GRCh38.p14) relative to the total length of the genome (assuming XX female genome length). The FGA was calculated by taking the sum of the weighted score for each aneuploid chromosome arm in the sample.

### CHARM scores

Chromosome Arm (CHARM) scores were retrieved from Davoli et al. (2013)(Davoli et al. 2013), specifically the scores calculated from the top 250 oncogenes and the top 300 tumor suppressor genes. To represent growth benefits as positive values and growth detriment scores as negative, we multiplied the reported CHARM scores by negative 1.

### Survival difference between MAWC and pq split per chromosome per tissue type

The difference in median survival between a pq split and MAWC chromosome was calculated for all chromosome and cancer type combinations that had a minimum of ten patients per chromosome aneuploid category (neutral, MAWC, and pq split) within that cancer type. Each chromosome and tissue type combination was calculated independently. The median survival was calculated for MAWC chromosomes within the cancer type, and subtracted from the median pq split survival. P-values correspond to the log-rank chi-square statistic. The significance threshold was set at p<0.05 after Bonferroni correction for number of chromosomes. NA values indicate a comparison where one or more groups had greater than 50% survival. Negative and positive NAs were determined by difference in mean survival.

### R packages

All analysis was performed in R (v4.4.1)(R Core Team 2024). The following packages were used: tidyr (v1.3.2)(Wickham et al. 2015), tidyverse (v2.0.0)(Wickham et al. 2019), reshape2 (v1.4.5)(Wickham 2007), ggplot2 (v4.0.3)(Hadley Wickham 2016), ggpubr (v0.6.2)(Alboukadel Kassambara 2026), survival (v3.8-6)(Terry M Therneau et al. 2026), ggsurvfit (v1.2.0)(Sjoberg et al. 2022), and survminer (v0.5.2)(Kassambara et al. 2016).

### Code availability and data access

All code and dependency files used to analyze data and to plot figures are available on Github https://github.com/kschukken/pqSplit.

## Author Contributions

KMS: Conceptualization, Data Curation, Investigation, Visualization, Formal Analysis, and Writing - Original Draft. TSD: Investigation and Writing - Review & Editing. BH: Investigation and Writing - Review & Editing. JMS: Supervision, Funding acquisition. SJA: Supervision, Funding acquisition, and Writing - Review & Editing.

## Acknowledgements

We thank Marc Vittoria (Yale School of Medicine) for feedback on the manuscript. K.M.S received a USA National Institute of Health (NIH) F32 fellowship (1F32CA265041). T.S.D. was supported by a National Institute of General Medical Sciences of the National Institutes of Health (NIGMS) T32 training grant (T32GM158462). B.H. received a La Caixa Junior Leader Fellowship (ID100010434 LCF/BQ/PR23/11980033) and was hosted by the Centro Nacional de Investigaciones Oncológicas (CNIO) which is supported by the Instituto de Salud Carlos III and recognized as a ‘Severo Ochoa’ Centre of Excellence (CEX2024-001442-S) by the Spanish Ministry of Science and Innovation (MCIN/AEI/10.13039/501100011033). Research in the Sheltzer Lab is supported by NIH grant R01CA276666, a Melanoma Research Alliance grant (#1576215), a Hevolution/AFAR grant, an Andrew McDonough B+ Foundation grant, a grant from the Colorectal Cancer Alliance, and an American Cancer Society Mission Boost grant. S.J.A. received a Cancer Research UK Clinician Scientist Fellowship (RCCCSF-May23/100001), and is supported by The Pew Charitable Trusts and The Alexander and Margaret Stewart Trust.

## Supplementary Methods

The majority of tumor samples in the TCGA chromosome arm copy number data contained NA values for one or more chromosome arm. Taylor et al. (2018) (Taylor et al. 2018) classified chromosome arm copy number based on Mean Fraction Altered (MFA). Chromosome arms whose MFA was ≥80% in one direction were classified as either lost (“-1”) or gained (“+1”), while those with <20% MFA, were classified as neutral (“0”), and chromosome with intermediate MFAs (20%-80%) were classified as other (“NA”); i.e. NA values indicated sub-chromosomal gains or losses.

We analyzed the TCGA data using three methods to handle NA values. In method 1, NA values were set to 0, effectively setting the MFA cutoff for neutral chromosomes to <80%. Method 1 is most comparable to how MSK-MET data was analyzed (where <90% MFA was neutral). Method 1 is used throughout this manuscript. In method 2, we excluded all tumor samples containing NA values, reducing the dataset from 10,440 to 2,499 tumor samples. This substantially affected the statistical power and preferentially excluded highly aneuploid TCGA tumor samples, so this method was not used further. For method 3, we excluded chromosomes with NA copy number values for either arm and calculated pq split and MAWC frequencies per tumor relative to the number of non-NA (sub)metacentric chromosomes. This method preserved sample size, but the data may have overestimated aneuploidy per tumor. Using method 3, we confirmed that increasing pq split frequency (0%, >0-15%, 15-40%, >40% of (sub)metacentric chromosomes) was still associated with significantly shorter survival (p=0.012, p=5E-4, p=1E-3, respectively). Frequency cutoffs were set to mimic chromosome number cutoffs of a tumor where all chromosome copy numbers are known. For example, the cutoff between low and medium pq split chromosomes was between 2 and 3, and there are 17 (sub)metacentric chromosomes, so the frequency cutoff was set between 2/17 (12%) and 3/17 (18%). While low MAWC frequency (0-15%) had a lower median survival relative to no MAWC (p=8E-38), intermediate MAWC frequency (15-40%) was not associated with a further decrease survival (p>1 after Bonferroni correction), and high MAWC frequency (>40%) was associated with improved outcome relative to intermediate frequency (p=1E-3). These results were consistent with method 1. Given the concordance between methods 1 and 3, and the similar MFA cutoffs between TCGA method 1 (neutral if <80%) and the MSK-MET threshold (neutral if <90%), we implemented method 1 throughout the manuscript.

**Supplementary Figure S1:**
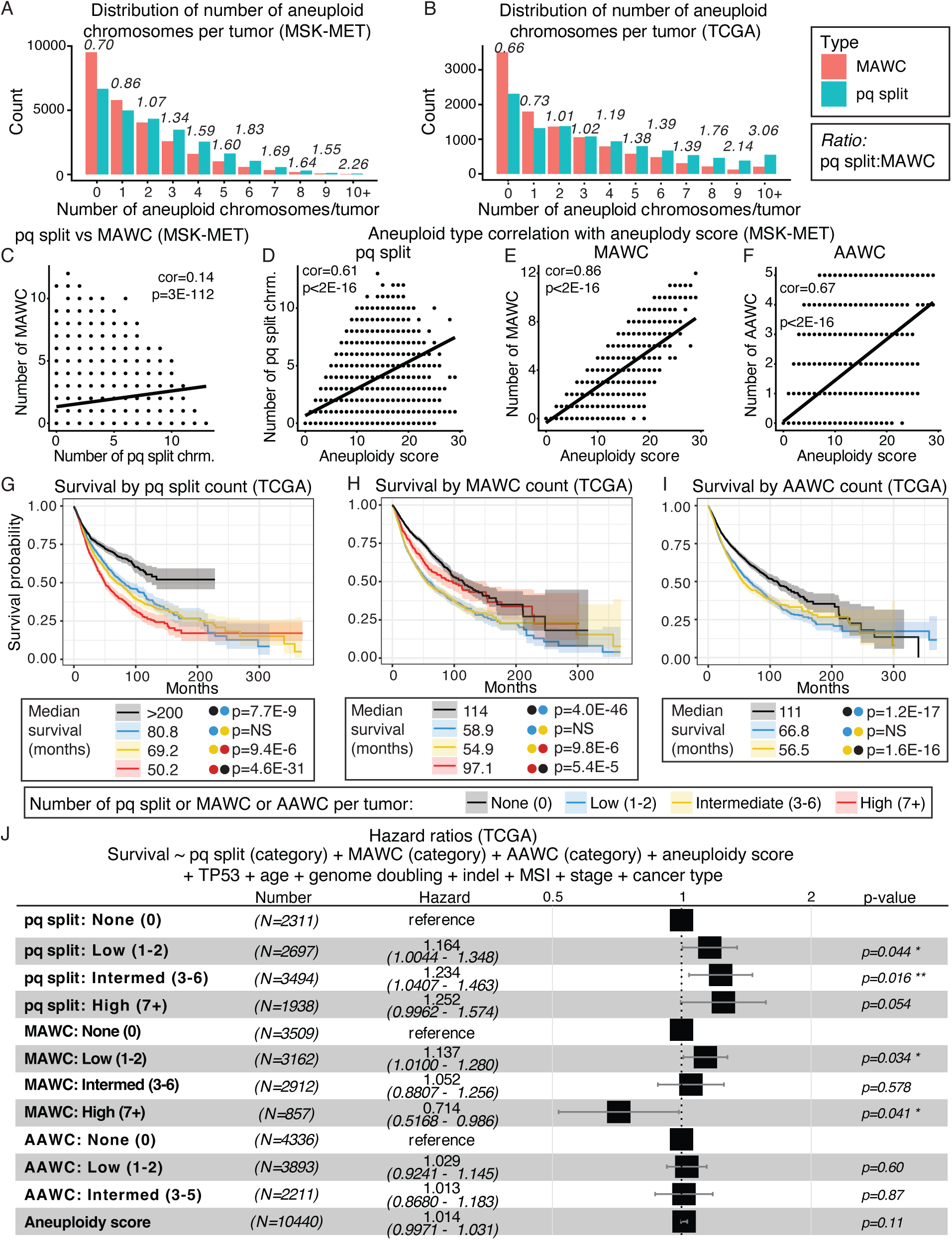
Pq split chromosomes are associated with lower patient survival than MAWC in TCGA data. A-B) Distribution of the number of pq split or MAWC chromosomes per tumor in the A) MSK-MET cohort, and B) TCGA cohort. The pq split:MAWC ratio is stated above each category. C-F) MSK-MET cohort: Pearson correlation between C) MAWC and pq split chromosomes, D) pq split and aneuploidy score, E) MAWC and aneuploidy score and F) AAWC and aneuploidy score. G-I) Survival curves for patients with tumors with none (0), low (1-2), intermediate (3-6), or high (≥7) number of G) pq split chromosomes, H) MAWC, or I) AAWC. Data from TCGA cohort. J) Hazard ratios for pq split chromosome category, MAWC category, AAWC category, and aneuploidy score, with covariates: *TP53* status, patient age, genome doubling, indel status, MSI status, tumor stage, and cancer type in TCGA data. Figure contains MSK-MET and TCGA cohort data, as indicated.

**Supplementary Figure S2:**
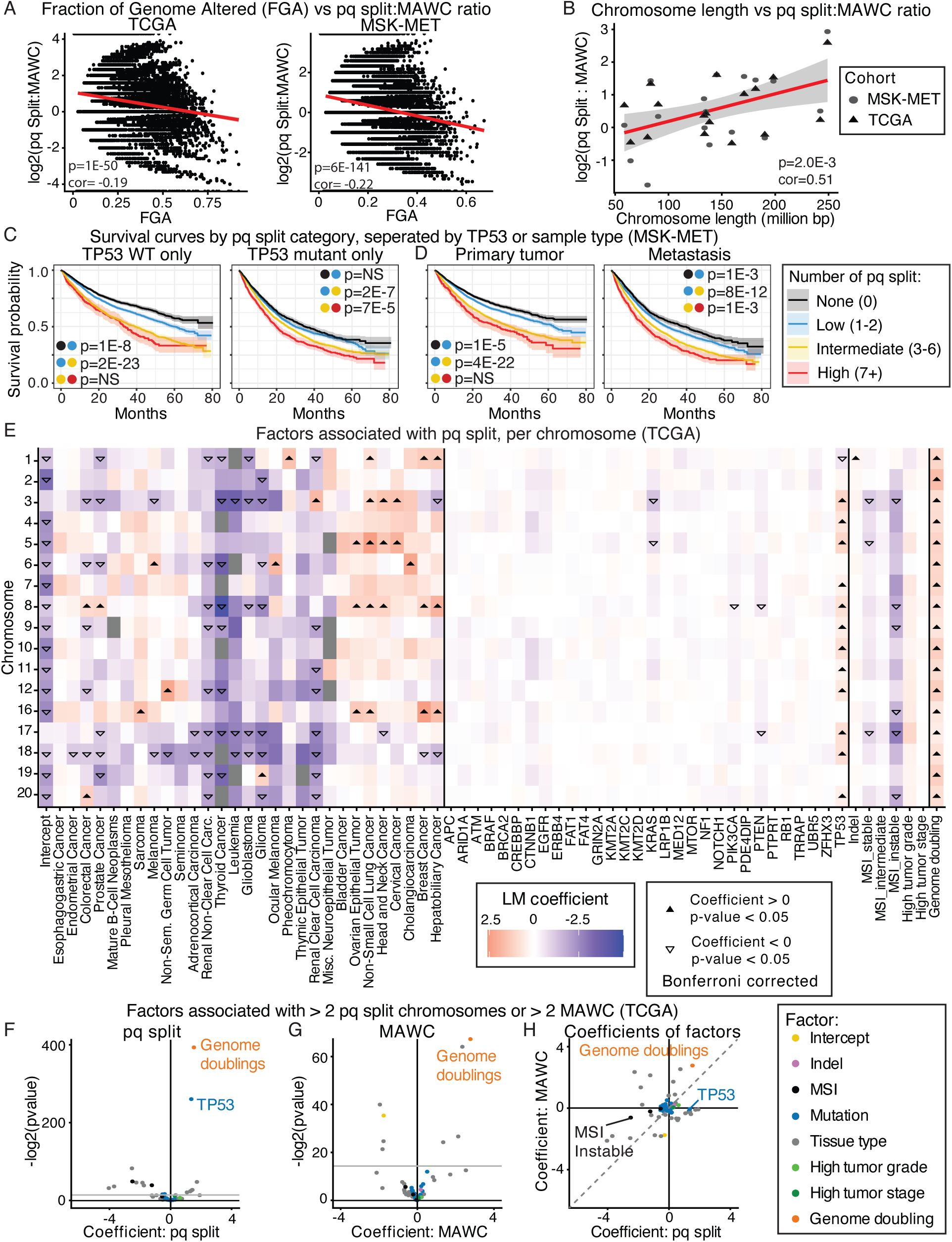
Factors correlated with pq split chromosomes. A) Log2 transformed pq split:MAWC ratio relative to the Fraction of Genome Altered (FGA) in TCGA cohort (left) and MSK-MET cohort (right). P-values and correlation scores from Pearson correlation. B) Pearson correlation between chromosome length (millions of bp) and log2 transformed pq split:MAWC ratio for that chromosome. C-D) Survival curves for patients with a none (0), low (1-2), intermediate (3-6), or high (≥7) number of pq split chromosomes, divided by C) *TP53* status or D) sample type (primary/metastasis). P-values between aneuploid categories indicated by color. E) TCGA cohort: Multivariate logistic regression analysis of pq split odds per (sub)metacentric chromosome. Significance (p<0.05 after Bonferroni correction) is indicated for increased (filled triangles) or decreased (hollow triangles) correlation with pq split chromosomes. F-H) TCGA: the coefficients and p-values from a multivariate logistic regression for factors associated with F) >2 pq split chromosomes or G) >2 MAWC. Significance (p<0.05 after Bonferroni correction) is indicated by a vertical grey line. H) The coefficients per factors associated with pq split and MAWC plotted against each other. The grey dotted line indicates equal coefficient values between pq split and MAWC. Figure contains TCGA and MSK-MET cohort data, as indicated.

**Supplementary Figure S3:**
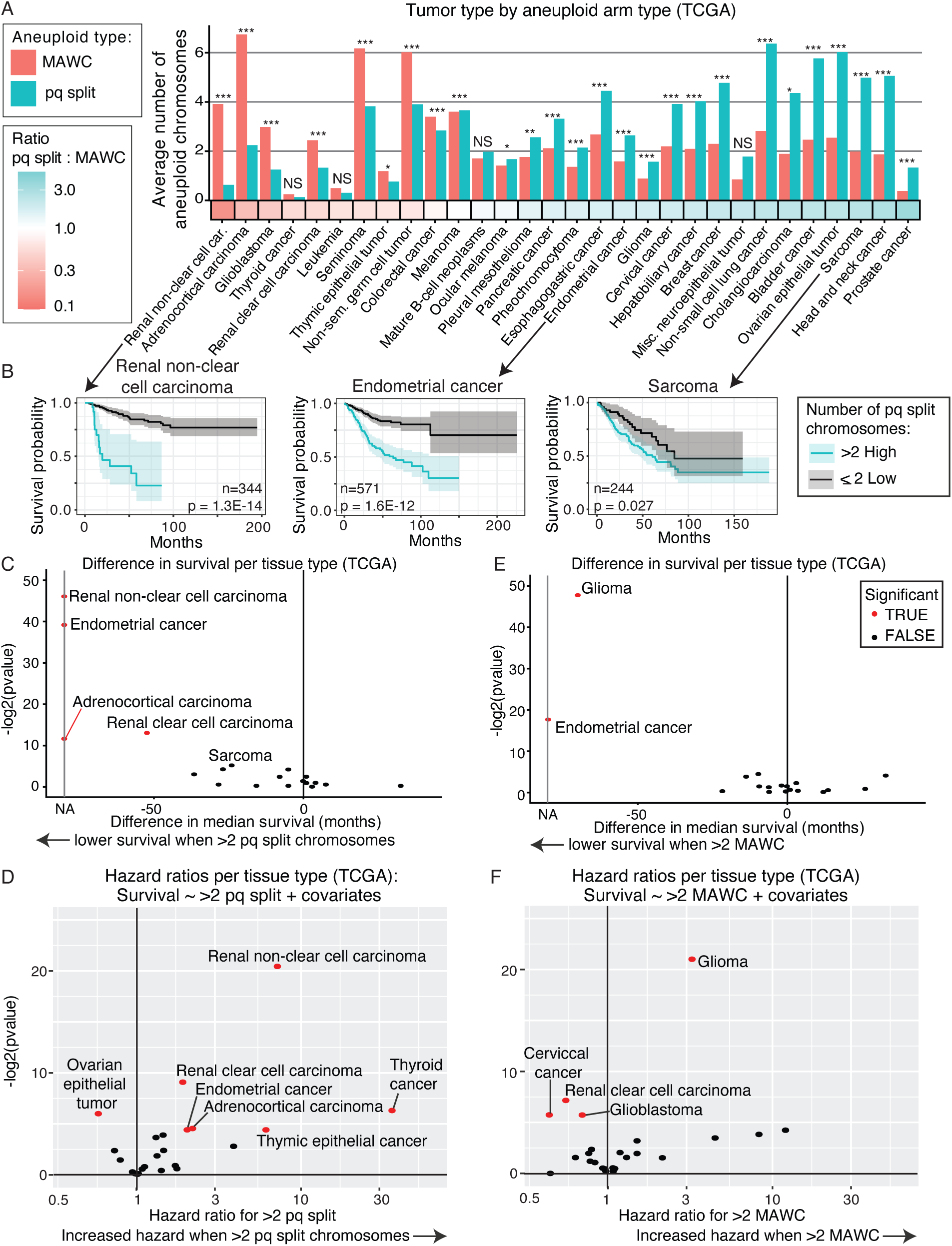
Most cancer types with pq split chromosomes in the TCGA cohort are associated with lower patient survival. A) The average number of pq split chromosomes and MAWC per tumor type in TCGA data. The pq split to MAWC ratio is indicated below the x axis. Chi-squared p-values comparing pq split and MAWC counts per tissue type relative to total counts. B) Survival curves by pq split category (>2 high or ≤2 low) for three tumor types. C) Per tumor type, difference in median survival between patients with >2 (high) compared to patients with ≤2 (low) pq split chromosomes. Significant differences (p<0.05 after Bonferroni correction) indicated in red. D) Per tumor type, hazard ratios for patients with >2 (high) pq split chromosomes, with covariates for *TP53* status, patient age, genome doubling, indel status, MSI status, and tumor stage. Significant differences (p<0.05 after Bonferroni correction) indicated in red. E) Per tumor type, difference in median survival between patients with >2 (high) vs ≤2 (low) MAWC (as in C). F) Per tumor type, hazard ratios for patients with >2 (high) MAWC (as in D). The figure contains TCGA cohort data. P-values: *<0.05, **< 0.005, ***<0.0005

**Supplementary Figure S4:**
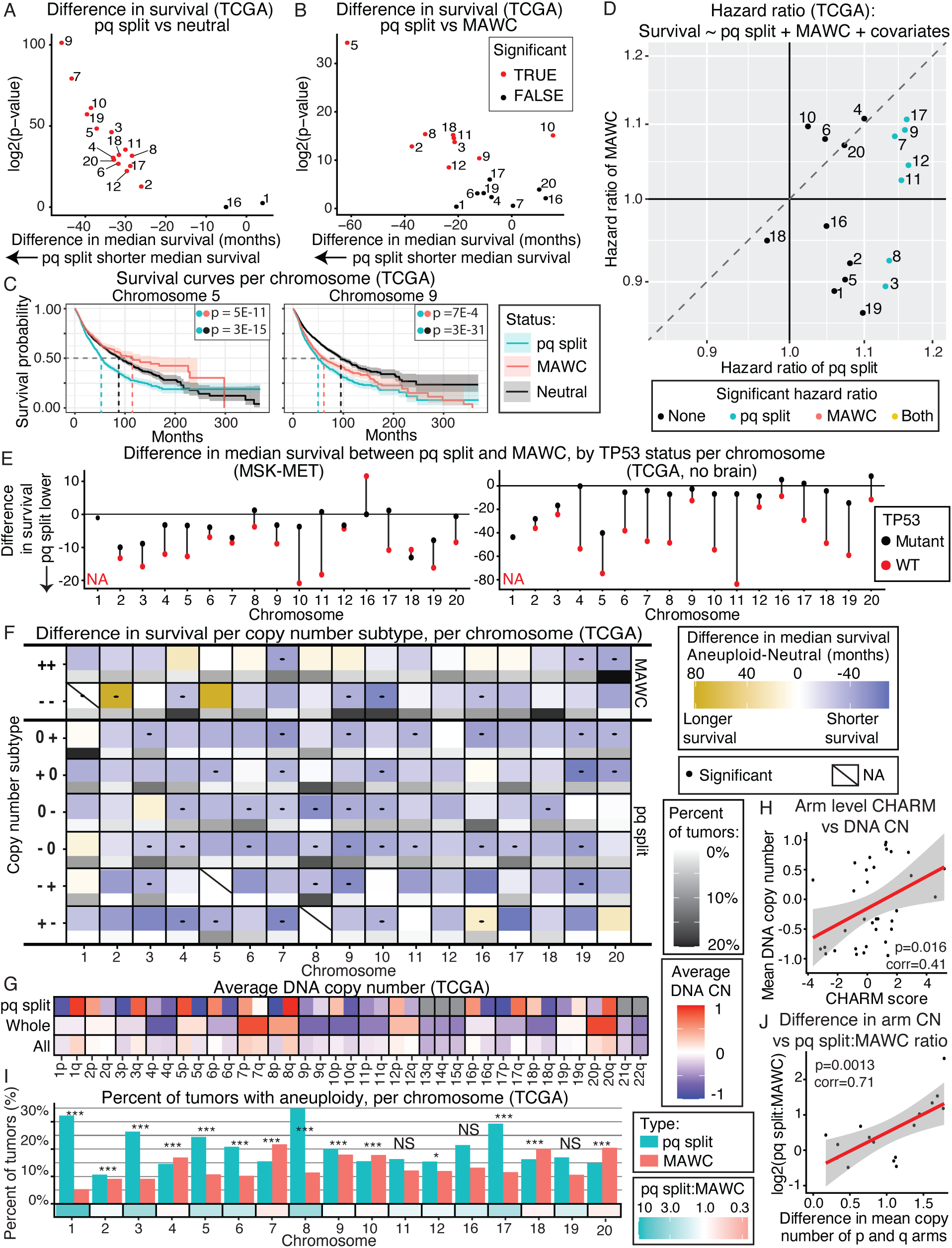
For most chromosomes, pq split is associated with lower median survival than MAWC in TCGA data. A-B) Difference in median survival and corresponding p-value between patients with A) a pq split chromosome vs neutral, or C) a pq split chromosome vs MAWC, per chromosome. Significant differences (p<0.05 after Bonferroni correction) are labeled in red. C) Survival curves for patients with neutral, pq split or MAWC chromosome 5 (left) and 9 (right). Median survival associated with each chromosome type displayed with a dotted line. D) Hazard ratios of pq split or MAWC chromosomes relative to neutral copy of that chromosome, per chromosome arm. Chromosomes with significant (p<0.05 after Benjamini-Hochberg correction) hazard ratios for pq split chromosomes, MAWC, or both were labeled. Hazard ratio covariates include *TP53* status, patient age, genome doubling, indel status, MSI status, cancer stage, and cancer type. E) The difference in median patient survival between tumor samples with a pq split or MAWC, per chromosome, separated by *TP53* status. *TP53*-WT chromosome 1 values are NA because greater than 50% of patients survive, so median survival could not be calculated. F) The difference in survival (months) between patients with indicated copy number subtype and patients with a neutral copy of that chromosome. Black dashes indicate no median survival as greater than 50% of patients with that copy number subtype survived or there were no tumors with that subtype (longer survival, yellow; shorter survival, purple). A black dot indicates the copy number subtype has significantly (p<0.05 after Bonferroni correction) different survival from neutral copy number. The percentage of tumors with the indicated copy number subtype is shown as a greyscale bar at the bottom of the cell. G) Average relative chromosome arm copy number per chromosome arm across all tumor samples, tumor samples that contain a whole chromosome aneuploidy for that chromosome, and tumor samples with a pq split for that chromosome. H) Pearson correlation between the arm level CHARM scores and the average relative DNA copy number per arm of pq split chromosomes. I) Percent of tumors with a pq split chromosome or MAWC, per chromosome. The pq split to MAWC ratio is indicated below the x-axis. Chi-squared p-values comparing pq split and MAWC counts per chromosome to total counts. J) Pearson correlation between the difference in mean DNA copy number between the p and q arms of a pq split chromosomes versus the log2 pq split:MAWC ratio. Figure contains TCGA and MSK-MET cohort data, and CHARM scores (Davoli et al. 2013) as indicated. P-values: *<0.05, **< 0.005, ***<0.0005

**Supplementary Figure S5:**
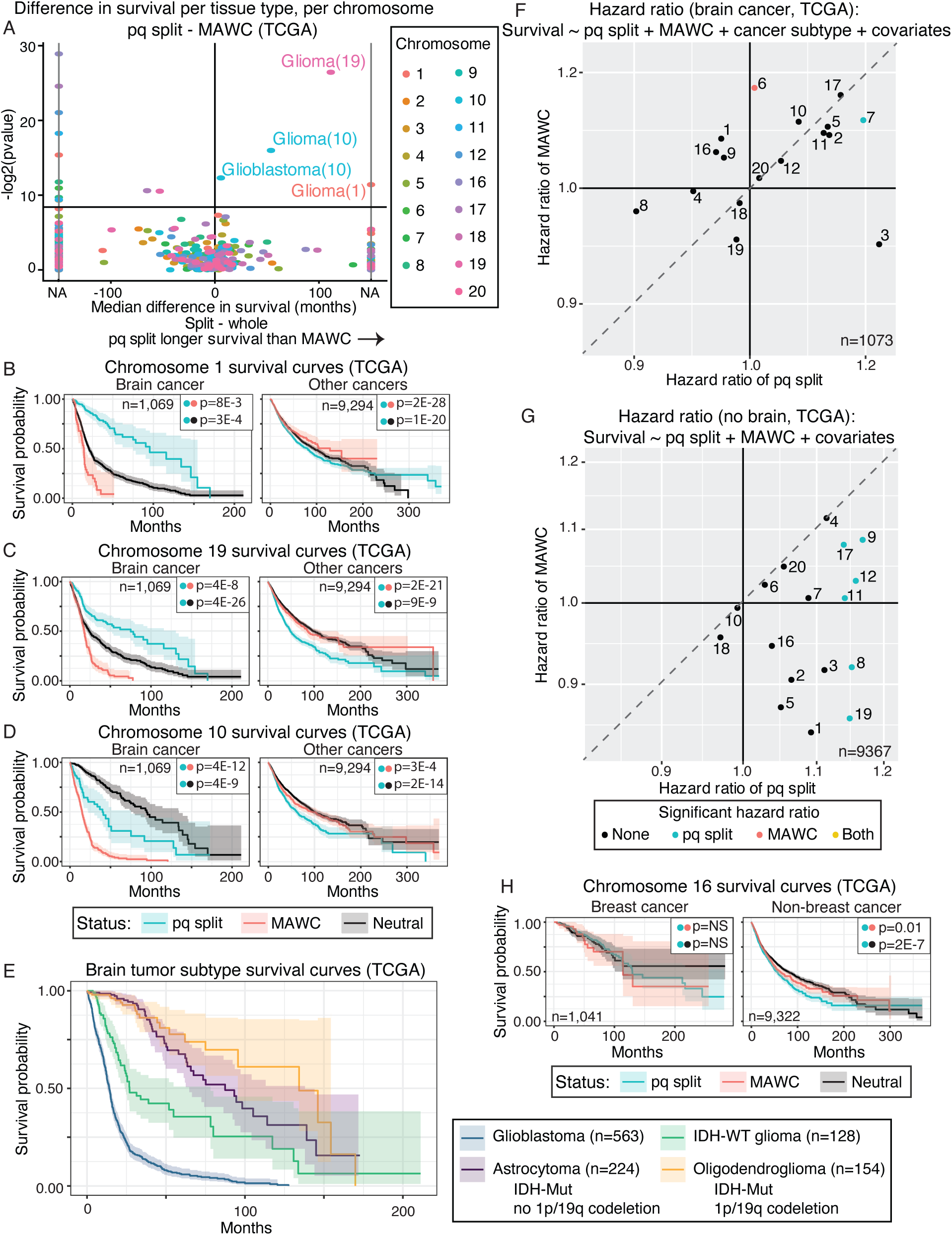
Brain tumor subtypes are associated with specific pq splitting patterns. A) Difference in median survival between patients with a pq split chromosome and patients with MAWC tumors, per chromosome and tissue type. Horizontal line indicates significance threshold after Bonferroni correction for number of chromosomes. B-D) Survival curves for brain cancer and non-brain cancer patients by aneuploidy status of chromosome B) 1, C) 19, and D) 10. E) Survival curves for brain cancer patients divided by brain cancer subtype. F-G) Hazard ratios of pq split or MAWC chromosomes relative to neutral copy of that chromosome. Chromosomes with significant hazard ratios for pq split chromosomes, MAWC, or both were labeled (p<0.05 after Benjamini-Hochberg correction). Hazard ratios in F) brain cancer only correcting for brain subtype, and G) all cancer types except brain. H) Survival curves by chromosome 16 status in breast cancer and non-breast cancer patients. Figure displayed TCGA cohort data.

